# Lost in Translation: Learning a Risk Map from Sound

**DOI:** 10.64898/2026.12.13.773639

**Authors:** Evgeniya Lukinova, Rien Sonck, Yui Ying Wong, Jeffrey C. Erlich

## Abstract

Balancing risk and reward is critical for decision-making and plays an important role in many domains across an individual’s personal and professional life. Greater risks may be compensated by greater rewards, but what if the risks are represented in an unfamiliar way? Like a Geiger counter’s clicking rate, many real-world risk signals arrive not as numbers or words but as raw sensory cues: a sound, a flash of color, or a change in frequency. Instead of presenting risk and reward explicitly (as done in the majority of studies), we developed a novel nonverbal risk task in which participants learn to map sound and color cues to reward magnitude and to risk (probability of reward). The task was developed iteratively with only participants who demonstrated sensitivity to reward and probability in learning stages proceeding to the main nonverbal task. The same participants also completed a standard verbal risk task, allowing direct within-subject comparison. Participants’ choice data were fit using classic economic models. We show that risk preferences inferred from the nonverbal task differ systematically from those obtained in a conventional verbal risk task both in the level and in the variability. The nonverbal task included more risk-seeking behavior and yielded a broader distribution of risk attitudes. Furthermore, decisions were faster on average in the nonverbal task, consistent with partially distinct decision processes. Nevertheless, risk estimates derived from the two tasks were positively correlated within subjects, suggesting a degree of overlap between paradigms. These results provide a foundation to bridge studies of risk attitudes across species.

## Introduction

Understanding the determinants of risk-taking is important because variation in risk preferences influences health, welfare, and survival (Williams, 2003; Ahmed, 2018; Clifton et al., 2018). Both excessive and inadequate risk-taking can be maladaptive, and evidence from twin and genome-wide association studies indicates that genetic factors explain a moderate proportion of this variation (Xuan et al., 2017; Rao et al., 2018; Anokhin et al., 2009).

An individual’s risk attitude reflects whether the presence of risk increases or decreases the subjective value of a reward (Bernoulli, 1954). Formal definitions of risk attitude depend on the model of risky choice. In expected utility theory, risky options are represented as reward-probability pairs, and choices are assumed to maximize expected utility, defined as the probability-weighted average utility of possible outcomes (Von Neumann and Morgenstern, 1953). Within this framework, risk attitude is determined by the shape of the utility function: linear, concave, and convex utility functions correspond to risk-neutral, risk-averse, and risk-seeking preferences, respectively. For example, a risk-neutral individual would be indifferent between a guaranteed reward of *x* and a 50/50 gamble yielding either 2*x* or nothing, but a risk-averse one would prefer the guaranteed reward, as uncertainty lowers the gamble’s subjective value below *x*. By contrast, mean-variance models characterize risk as the variability of outcomes around their expected value (Markowitz, 1968). These models, widely applied in portfolio theory (Markowitz, 1968; Sharpe, 1964), define risk attitude as sensitivity to outcome variance. For instance, a variance-averse individual may prefer a 50/50 lottery paying $25 or $35 over one paying $15 or $45, despite both lotteries having the same expected value of $30.

As human decisions under risk are thought to share evolutionary origins with risk-sensitive behaviors observed in other animals, animal models offer a powerful framework for investigating the genetic and neural mechanisms underlying risky choice. Studies of non-human primates mostly report risk-seeking choice (Hayden and Platt, 2007; Heilbronner et al., 2011; O’Neill and Schultz, 2010; So and Stuphorn, 2010, but see Eisenreich and Hayden, 2018; Yamada et al., 2013 for exceptions). This preference can reverse as reward size increases, with monkeys becoming risk-averse for larger rewards (Stauffer et al., 2014), leaving the overall risk-seeking tendency linked to the small stakes and repeated nature of the gambles (Heilbronner and Hayden, 2013).

Rodent studies, in contrast, have found mixed preferences for safe and risky options, with no consistent bias in either direction (Larkin et al., 2016; Stopper and Floresco, 2011; Sugam et al., 2014; Floresco et al., 2018). Humans, in contrast, are typically shown to be risk-averse for gains (Kahneman and Tversky, 1979; Holt et al., 2002; Haushofer and Fehr, 2014), although it varies considerably with occupation (Hartog et al., 2002; Hill et al., 2019), gender (Levin et al., 1988; Eckel and Grossman, 2002), and age (Tymula et al., 2013; Rutledge et al., 2016). However, translating findings between species requires paradigms that do not rely on the verbal or numerical stimuli often shown to human participants but absent in animal experiments. The nonverbal risk task introduced in this paper was developed to elicit risk preferences through sound and color cues alone, in a format that can be presented to both humans and animals.

Beyond the species gap, the nonverbal format also distinguishes our task from the two dominant approaches to human risky choice: decisions from description, where outcomes and probabilities are stated explicitly, and decisions from experience, where participants learn the distribution by sampling outcomes over repeated draws, a distinction that gives rise to the description-experience gap (Hertwig et al., 2004; Hertwig and Erev, 2009; Ludvig and Spetch, 2011). Both formats use verbal cues, and decisions from experience further assume that sampling is extensive enough for participants to learn the underlying distribution. Our task departs from both: participants must infer what the auditory cues signal about choice options, plausibly with simple heuristics, and exposure is too brief for statistical learning. We therefore ask two questions: (1) can humans build an internal map of reward and risk from nonverbal cues, and (2) do the risk preferences expressed through this map align with those measured in a standard verbal task?

We collected choice data from human participants who completed both a nonverbal and a verbal risk task. In the nonverbal task, participants repeatedly chose between a surebet and a lottery whose reward magnitude and probability were communicated through learned auditory cues rather than explicit numerical descriptions. The same participants then completed a verbal task in which equivalent offers were presented numerically. We fitted trial-level choices with hierarchical Bayesian models implementing two complementary formulations of risk preference: a utility-curvature model based on expected utility theory and a mean-variance model that captures sensitivity to outcome variability. This allowed us to compare risk estimates across task formats and to examine how trial-by-trial subjective values related to decision response times. We are unaware of any previous studies that have compared risk preferences elicited through nonverbal sensory cues with those measured through numerical descriptions within the same human participants.

## Materials and Methods

### Subjects

A total of 55 subjects were considered in this paper: 32 (21 female; *M*_*age*_ = 19.29) participated in the in-person experiment - the offline study, and 23 (16 female; *M*_*age*_ = 21.43) were a part of the online study. The selected subject pool included subjects who were sensitive to offer’s lottery reward magnitude and probability (as detailed below), and who participated in both nonverbal and verbal tasks spread across several sessions.

### Offline Study

The nonverbal risk task was developed iteratively across multiple experimental phases, all run in a computer lab at NYU Shanghai. We report here on the successful phase of the study, conducted between Spring and Fall 2019, which involved 47 participants (29 female, *M*_*age*_ = 19.22). The study was approved by the IRB of NYU Shanghai. Participants were recruited from the NYU Shanghai student population and attended two laboratory sessions per week to minimize learning loss. They were informed that they could earn real money by collecting coins during the task; all other verbal instructions were kept to a minimum. At the end of the experimental session, participants received 2 CNY per coin plus a 30 CNY participation fee, paid electronically through WeChat or Alipay.

Participants progressed through learning stages and adaptive stages (SI) with only *N* = 32 reaching the nonverbal task, i.e. establishing sensitivity to reward magnitude and probability. During these training stages subjects learned how the nonverbal task worked, how to select a surebet option (blue circle) or a risky option (yellow circle) on a digital poke wall resembling the rodent one (Lukinova et al., 2019). They also trained their ear on how the sounds were associated with the risky option’s reward: the pitch of the tone indicated the magnitude of the reward, while the click rate added to the tone was mapped to the probability of receiving the reward.

Each nonverbal session followed the same timeline (Figure 1A). First, subjects initiated the trial and fixated, while hearing the sound cue (2 seconds). Then, they saw two circles (blue for surebet and yellow for lottery). The placement of the colored circles was randomized on the poke wall, using the three ports on the left and three ports on the right from the initiation and reward ports. Then, subjects made a choice by clicking on the reward port and received the corresponding reward following the choice. If reward was delivered, it was accompanied by a visual of coins and a rewarding coin dropping sound. Accumulated rewards were displayed as a stack of coins in the bottom-right corner of the screen.

**Figure 1.**
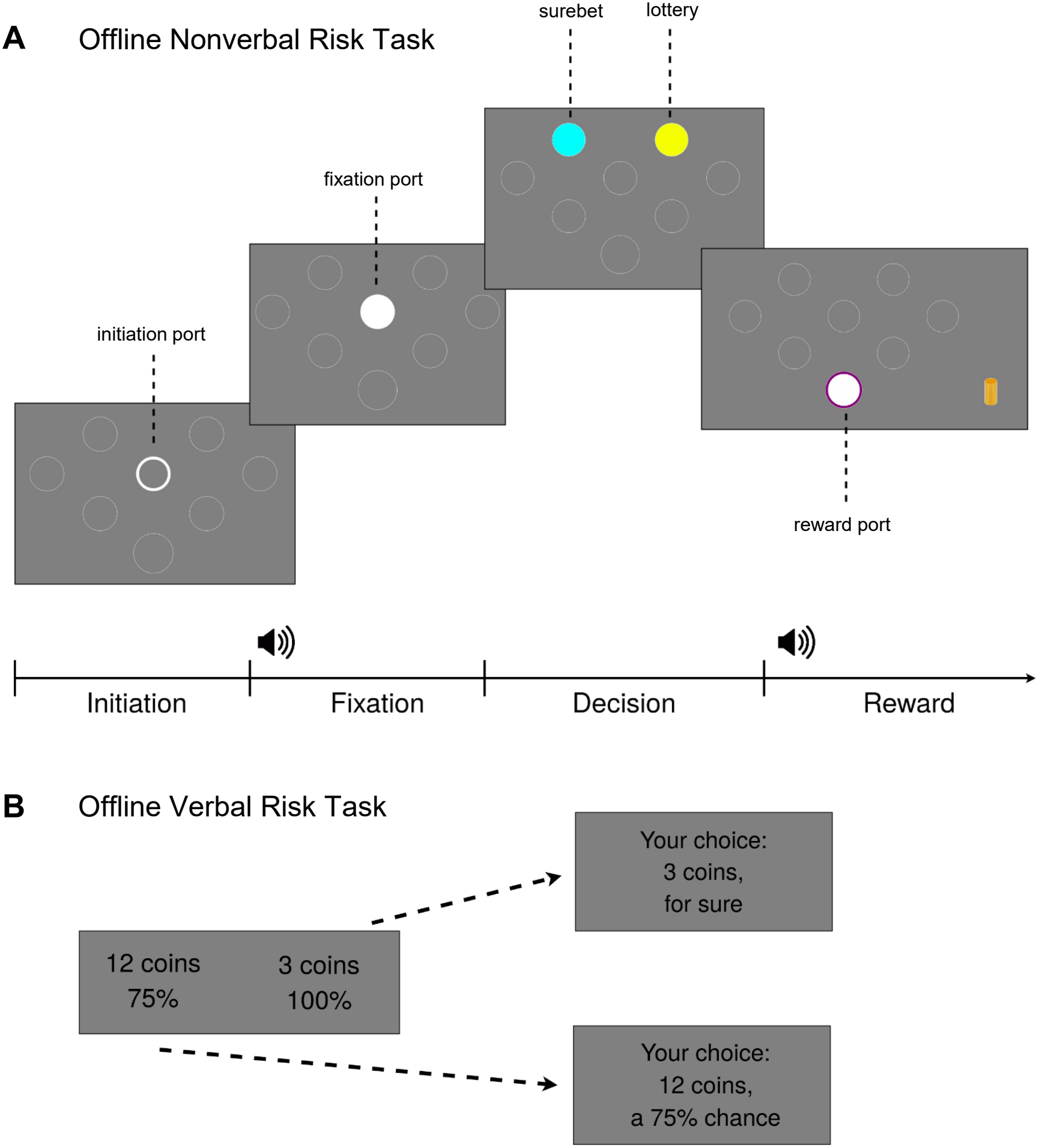
Offline Study Tasks. **A.**The poke wall, ports and timeline for the nonverbal risk task. Subjects had to click on the initiation port and fixate (not moving the mouse out of the fixation port) while hearing the sound mapped to lottery reward and probability in order to see the choice screen. The blue circle represented the surebet and the yellow circle represented the lottery. After the choice was made by clicking on one of the circles the reward port was activated to click on and collect reward (coins on the screen with ‘dropping coins’ sound dependent on the reward). **B**. The verbal task choice followed traditional risk paradigm, presenting two options written on the screen: surebet (100%) and a lottery option. After making a choice participants saw the confirmation screen and continued to the next trial.

Sensitivity in subjects’ choices was ensured by a generalized linear model (GLM). In standard R formula syntax:

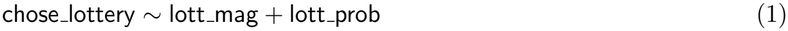

where `chose_lottery` is 1 if lottery was chosen on a trial and 0 otherwise, `lott_mag` is the lottery magnitude and `lott_prob` is the lottery probability on each trial. Sensitivity to stimuli was identified through both slope coefficients being statistically significant at the 0.05 level. All choice data collected up to that point were used by the GLM to determine whether participants would be invited to the next session.

Lottery choice sets varied across the Spring 2019 and Fall 2019 cohorts, with minor adjustments also occurring within cohorts. Table 1 summarizes the most commonly administered choice sets for each cohort. For example, the nonverbal risk task in Spring 2019 used five lottery reward magnitudes (2, 5, 8, 12, and 18 coins) associated with tone frequencies of (0.84kHz, 1.56kHz, 2.52kHz, 3.48kHz, and 5.4kHz, respectively), and three lottery probabilities (0.25, 0.50, and 0.75), associated with clicks per sound cue (2, 8, and 24, respectively) against the surebet option at 4 coins. The exact distribution of lottery offers depended on subjects’ choices in the training stages (SI). In a slightly modified version of the task, same probabilities were presented in blocks of 10-20 trials (not explicit to participants) providing them with more opportunities to experience the same probability in a sequence when choosing the lottery. Subjects made choices between the lottery and the surebet options across a number of trials, not exceeding 200 violation-free trials per session with at least two sessions per subject depending on the cohort. All preselected subjects from the nonverbal sessions (*N* = 32) returned for the verbal task.

**Table 1.** Choice sets across studies and cohorts.

| Study | Task | Cohort | *N* | Surebet | Lottery Reward (kHz) | Lottery Probability (clicks) |
|---|---|---|---|---|---|---|
| Offline Study | NV | Spring | 20 | 4 | 2 (0.84), 5 (1.56), 8 (2.52), 12 (3.48), 18 (5.40) | 0.25 (2), 0.5 (8), 0.75 (24) |
| Offline Study | NV | Fall | 12 | 3 | 2 (0.84), 5 (1.56), 8 (2.52), 12 (3.48), 15 (4.44), 18 (5.40) | 0.25 (2), 0.5 (8) |
| Offline Study | V | Spring | 20 | 4 | 2, 4, 6, 12, 18, 50 | 0.25, 0.5, 0.75 |
| Offline Study | V | Fall | 12 | 3 | 2, 3, 5, 8, 12, 15, 18, 50 | 0.25, 0.5, 0.75 |
| Online Study | NV V1 | All | 23 | 4 | 2 (0.84), 5 (1.56), 8 (2.52), 12 (3.48), 15 (4.44), 18 (5.40) | 0.25 (2), 0.5 (8), 0.75 (24) |
| Online Study | NV V2 | All | 23 | 6 | 2 (0.74), 5 (1.08), 8 (1.56), 12 (2.52), 15 (3.00), 18 (3.48), 22 (4.44), 25 (4.92), 28 (5.40) | 0.33 (2), 0.5 (8), 0.66 (24) |
| Online Study | V | All | 23 | 6 | 2, 5, 8, 15, 18, 22, 28 | 0.33, 0.5, 0.66 |

### Online Study

In total, 119 subjects (86 female, *M*_*age*_ = 23.28) participated in an online study hosted on Pavlovia.org (Peirce et al., 2022). The subjects were recruited through NYU Psychology Department SONA paid subject pool and this study was approved by the IRB of NYU Shanghai. Each subject received $5 (US dollars) for their participation until the end of the session plus a bonus between $5 and $20 depending on their choices. The sessions took around 30 minutes to complete.

Instead of extensive training stages (like in the offline study) subjects were given verbal hints about the meaning of the sound and started right away from the nonverbal risk task. After making choice, they were also shown the surebet/lottery magnitude as the coins and the lottery probability as the yellow sector of the circle (Figure 2A). Hints within the instructions were as follows:

**Figure 2.**
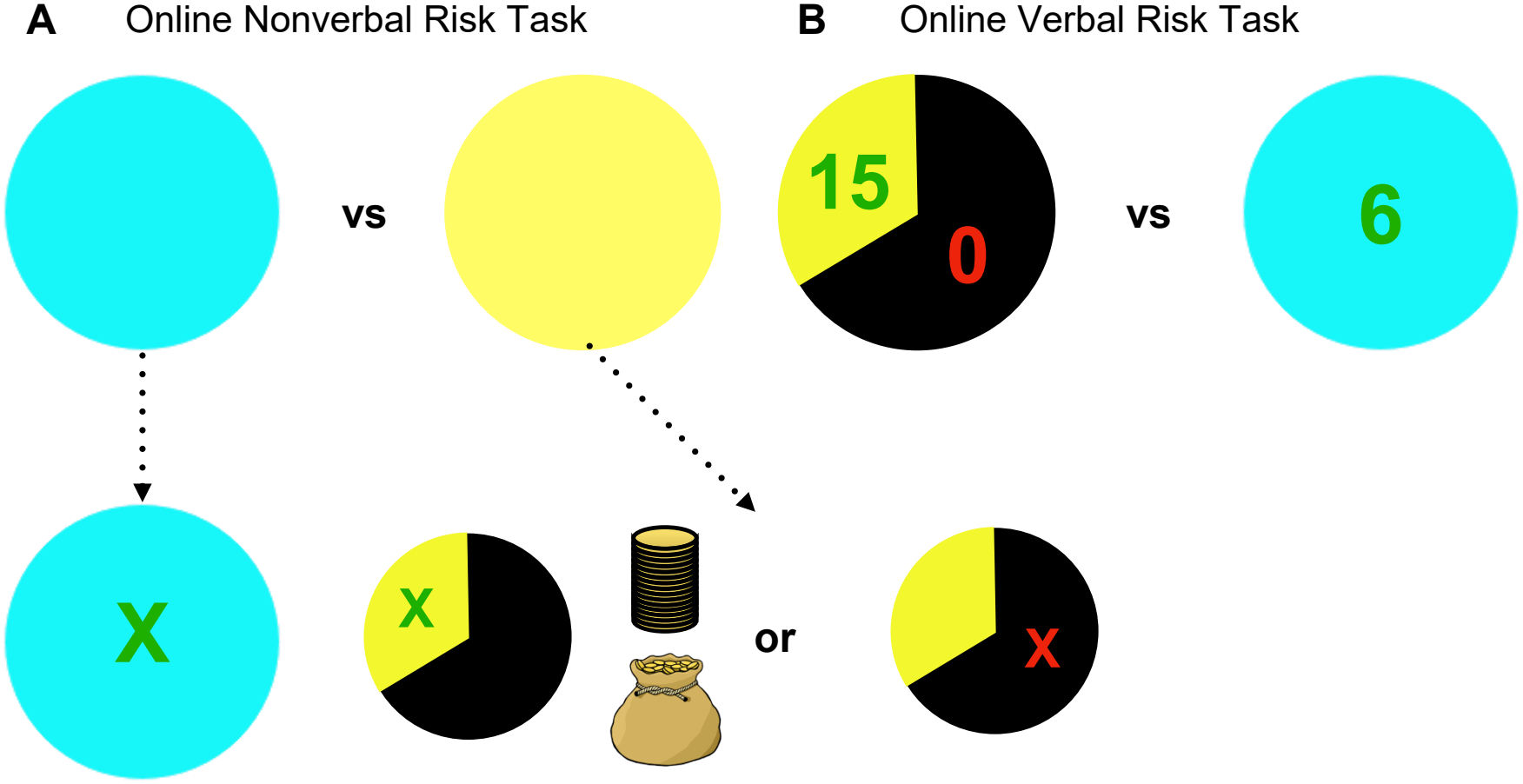
Online Study Tasks. **A.**The choice and the reward screens for the nonverbal task. The blue circle represents the surebet, the yellow circle represents the lottery, with magnitude and probability being indicated via a sound cue. Subjects heard the sound cue (2 seconds) and saw two circles, then made a choice and either got the constant reward for sure if they chose the blue circle or a random draw determined whether they got the lottery reward if they chose the yellow circle. In both cases the reward was shown as coins falling in the money bag. If lottery was chosen the sector of the circle colored in yellow indicated the probability (i.e. 33% of getting the reward here). **B**. The verbal task choice screen included similarly colored circles, with numbers on the circles representing the rewards and the yellow colored sector of the circle - lottery probability. Subjects made a choice, and then the next choice trial appeared. They learned about their reward only at the end of the session.

> “We would like you to play the game and earn coins. If you select the blue circle, coins you earn are always the same. If you select the yellow circle, coins you earn will vary. […] You will hear a sound in the beginning of each trial. Pitch of this sound varies with the number of coins. Rhythm of this sound varies with the chance to earn the coins. Please make sure you are not muted.”

Subjects started with about 20 trials where the coins did not count towards the total (SI) and continued with trials where each coin was worth money (from 180 to 200 trials per participant per session). The timeline was the same as for the offline task. Participants saw blue and yellow circles, selected one by pressing on it and saw their reward. The placement of the colored circles was randomized on the screen. There were two choice sets corresponding to two different values of the surebet: 4 and 6 in Table 1. The sound frequencies used were of a similar range as for the offline task: 0.74kHz - 5.4kHz. The 2, 8, and 24 clicks were used for both sets of probabilities, respectively. We followed up with *N* = 50 sensitive subjects (as per Eq. 1) for two more sessions of nonverbal task (using the latter choice set and about 170 trials). Finally, we identified 23 subjects who were sensitive to both reward and probability across all nonverbal sessions and returned for the verbal task.

### Verbal Risk Task

The offline study used traditional verbal risk design that spelled out the options, e.g., as a choice between 3 coins with 100% probability (surebet) and 12 coins with 75% probability (lottery option) as in Figure 1B. Subjects saw the confirmation of their choice, but only received reward at the end of the session. There were two choice sets for Spring and Fall 2019 cohorts with the same three lottery probabilities (Table 1). There were two blocks of 100 trials each in the task (total 200 trials). These blocks were identical in structure, and subjects were able to have a short break in between.

The online study adopted the nonverbal design with circles for the verbal task. Only now the reward was written on the circle (or circle sectors for the lottery option, i.e. 15 or 0 in Figure 2B) and the colored sector of one of the circles in yellow signified the lottery probability. The choice set included three lottery probabilities and seven lottery magnitudes with a surebet = 6 (Table 1). There was no feedback per trial, nor was there a confirmation screen (like in the offline study). There were 170 trials total presented in blocks by lottery probabilities.

The settings below were the same for both studies. The location of the surebet and lottery options were randomized in both studies. During the verbal task, the choices subjects made were recorded. At the end of the experiment one trial from two blocks was selected randomly and the choice on those trials was fulfilled. For example, if on the randomly selected trial participant chose “12 coins, 50%”, then the system flipped a coin and decided, whether they got 12 coins or got 0. If on the randomly selected trial participant chose “2 coins, 100%” they received an electronic payment equivalent of 2 coins. The exchange rates in both studies were chosen in such a way that cumulative reward from nonverbal task was similar to that across two trials of the verbal task.

### Modeling Risky Choice

We considered two functional forms of risk. This section describes each model in detail.

#### The rho-beta model

The *ρ*-*β* model characterizes risk preference through the curvature parameter *ρ* and choice sensitivity through the inverse-noise parameter *β*. The subjective utilities of the lottery and surebet are given by

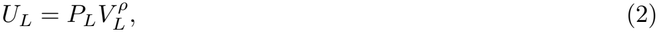

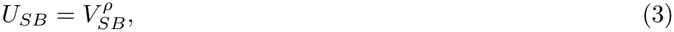

where *P*_*L*_ is the probability of receiving the lottery reward *V*_*L*_, and *V*_*SB*_ is the magnitude of the surebet.

Choice is modeled using a logistic choice rule:

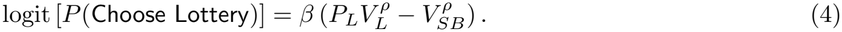

Here, *ρ* captures risk preference through the curvature of the subjective utility function, with lower values indicating greater concavity of the utility function. The parameter *β* represents inverse choice noise, or choice sensitivity: higher values of *β* indicate greater sensitivity to differences in subjective utility and therefore more deterministic choices, whereas lower values indicate greater choice stochasticity.

In the fitted model, the log-transformed inverse-noise parameter, `invrawnoise`, is estimated and transformed as

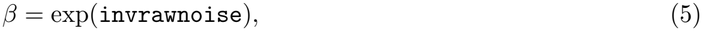

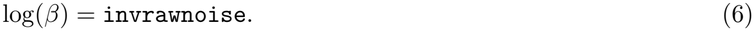

Thus, the parameter entering the logistic choice function is constrained to be positive, while `invrawnoise` can take positive or negative values. Both *ρ* and `invrawnoise` are modeled as a function of treatment (nonverbal or verbal task), with subject-specific variation in their treatment effects following a standard Stan syntax:

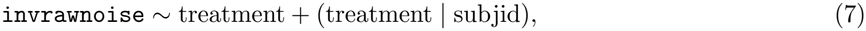

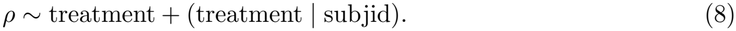

#### The kappa-beta model

The *κ*-*β* model characterizes risk preference through *κ* and choice sensitivity through the inverse-noise parameter *β*. The subjective utility of the lottery is defined as its expected value minus a risk penalty proportional to the lottery’s standard deviation:

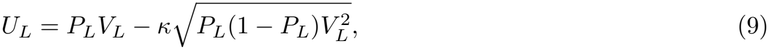

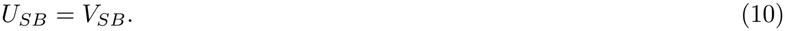

Choice is modeled using a logistic choice rule:

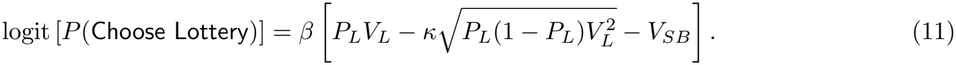

Here, *κ* captures sensitivity to the uncertainty associated with the lottery. Positive values of *κ* indicate greater sensitivity to uncertainty (i.e., greater risk aversion), whereas negative values indicate that greater variability increases subjective utility of the lottery, corresponding to risk-seeking preferences under this formulation. The interpretation of *β* is the same as for the *ρ*-*β* model. Both *κ* and `invrawnoise` (log(*β*)) are modeled as a function of treatment, with subject-specific variation in their treatment effects (as in the *ρ*-*β* model).

### Analysis

All subject fits were done in R (version 3.6.3) by estimating the posterior distribution over model parameters with weakly informative priors using the `rstan` package (v2.21.2; Stan Development Team, 2020). `rstan` is the R interface of Stan (Stan Development Team, 2020), a probabilistic programming language that implements Hamiltonian Monte Carlo (HMC) algorithm for Bayesian inference. Choices were aggregated into counts of lottery choices per subject, task and offer (reward magnitude, probability, surebet) and modeled with a binomial likelihood. For each functional form, one hierarchical model including all 55 subjects from both studies was fit. Subject-level fits reported in the results are posterior means of the subject-specific coefficients.

All other analyses were performed in Python (version 3.12.2).

To compute average first-order stochastic dominance, we counted the number of lottery choices that violated first-order stochastic dominance, i.e. choosing the lottery when the surebet magnitude is higher than or equal to the lottery magnitude (surebet-dominant trials). We then obtained the percentage by dividing the resulting number by the total number of surebet-dominant trials. Trial-level subjective values (SVs) were calculated using individual parameter estimates from the fitted *ρ*-*β* and *κ*-*β* models according to equations 2,3 and 9,10, respectively. For both models, the difference in subjective value (Δ*SV*) was calculated as lottery SV minus surebet SV for each trial.

Group differences were assessed using resampling tests with 2,000 iterations. Subjects’ variables in offline and online studies were compared with permutation tests of the difference in means, shuffling group labels to build a null distribution. Nonverbal and verbal tasks’ variables were compared with paired bootstrap tests, obtaining a distribution of the mean nonverbal −verbal difference and comparing it to zero. Two-tailed *p*-values reflect the proportion of resampled differences at least as extreme as the observed one (for the paired test, as extreme as zero), with 2,000 resamples making the smallest possible value of *p* to be 0.001. 95% intervals are provided for each comparison. All reported correlations are Pearson correlation coefficients.

To test whether decision response times (RT) tracked model-derived value differences, we first fit linear mixed-effects models of log-transformed decision RTs using the statsmodels package in Python. Mixed models with random slopes by subject converged to a boundary of the parameter space, so we only report on the fixed-effects regressions. Fixed effects were the absolute difference in subjective value between lottery and surebet (|Δ*SV*|, log-transformed and *z*-scored), task (V as reference, NV), their interaction, and the probability of reward. Fixed-effects models were estimated via within-subject demeaning with standard errors clustered by subject and two-sided *t*-tests using *N*_*subjects*_ −1 degrees of freedom. Decision RTs and absolute value differences were log-transformed due to them being strictly positive and right-skewed (Figure S3, SI). Of the 28,310 trials, 8 with response times above 50 seconds were excluded, leaving 28,302 trials from 55 subjects. Then, log |Δ*SV*| was *z*-scored over these retained trials. Two separate models were fit corresponding to differences in SVs calculated from *ρ*-*β* and *κ*-*β* fits.

## Results

The main analyses of this paper follow subjects across nonverbal and verbal risk tasks. The main subject pool includes a total of 55 subjects (37 female; *M*_*age*_ = 20): *N* = 32 subjects who participated in the in-person nonverbal and verbal tasks (offline study) and *N* = 23 subjects who participated in the online study at Pavlovia.org (Peirce et al., 2022).

In the nonverbal task, subjects made a choice between a surebet and a lottery option, with magnitude and probability signaled by a sound cue (Figures 1 and 2). We included 127 sessions (6,321 trials) in the offline study and 66 sessions (11,724 trials) from subjects online. All 55 subjects were sensitive to both lottery magnitude and probability (as tested by a GLM, Materials and Methods) and were invited to the subsequent session(s) featuring the verbal task (offline: two sessions per subject, 6,402 trials; online: one session per subject, 3,863 trials). Approximately 50% showed sensitivity (e.g., out of 119 subjects who participated online only 50 were invited to the follow-up sessions) and further reduction in the cohort size was due to attrition. In the verbal task, subjects made a choice between a surebet and a lottery option, with offers communicated in writing.

In general, the offers were designed such that a risk-neutral subject would choose the lottery 50% of the time. For the nonverbal task, the proportion of lottery choices was 51% on average, robust to the order of sessions, and between offline and online studies according to permutation tests (all *p >* 0.1), but significantly higher than that for the verbal task (*M*_*NV*_ = 0.51 & *M*_*V*_ = 0.44, *p* ≤ 0.001). We included offers that were strictly dominated by the surebet, in which no rational subject (as in Von Neumann and Morgenstern, 1953) would choose the lottery. The frequency of first order violations in the nonverbal task was 20% on average, significantly different between offline and online studies (*M*_*offline*_ = 0.15 & *M*_*online*_ = 0.28, *p* ≤ 0.001). This is higher than what was found in tasks where the offers were described using text (Tymula et al. (2013) reported ~ 5% for the same age group), but consistent with previous investigations of nonverbal economic decision-making (Lukinova et al., 2019). In the verbal task, the violations were low as expected for both studies averaging 2%.

We considered two functional forms of risk. First, risk tolerance *ρ* was modeled as the curvature of a power-law utility function, *U* = *V* ^*ρ*^ (Eq. 4), with *ρ <* 1 indicating risk aversion and *ρ >* 1 indicating risk seeking. Then, risk tolerance was formulated as the degree of aversion to the variability of the expected distribution of returns (*κ*), as in the mean-variance models (Eq. 11). In this case, *κ >* 0 indicates variance aversion and *κ <* 0 indicates variance seeking. We fit subjects’ choices with a Bayesian hierarchical model (BHM), implemented in brms (Bürkner, 2017), estimating subject-level risk via *ρ* and *κ* parameters with random effects capturing individual variability around group-level means. An example of subject fits for nonverbal and verbal tasks as well as the criteria fulfillment checks to qualify for the follow-up sessions are provided in Figure S2 (SI).

The mean parameter estimates are provided in Table 2 and the distributions in Figure 3 (A,B). We found that more subjects show risk-seeking behavior in the nonverbal task (*ρ >* 1 for 51% of subjects in the nonverbal vs 20% in the verbal task; *κ <* 0 for 55% vs 22%) than would be expected from the literature, which typically reports risk aversion in humans for gains (23and Me Research Team et al., 2019; Tymula et al., 2013). Also, the SD of the parameters was twice as high for nonverbal task compared to the verbal one (Table 2, Figure 3). Choices were also much noisier in the nonverbal compared to the verbal task: the inverse-noise parameter was about five times smaller (exp of the mean log *β* was 0.44 in the nonverbal vs 2.32 in the verbal task under the *ρ*-*β* model). The differences of parameter values across tasks were statistically different from zero as per paired bootstrap tests (with all 95% bootstrap intervals not including zero, and all *p* ≤ 0.002). Still, there was no significant difference between fits both across studies and gender according to the permutation tests (all *p >* 0.1).

**Table 2.** Fitted risk parameters summary statistics. Mean (SD).

| Parameter | Nonverbal | Verbal |
|---|---|---|
| *ρ* | 1.07 (0.56) | 0.76 (0.28) |
| *κ* | −0.04 (0.65) | 0.23 (0.32) |
| log *β* (*ρ*-*β*) | −0.83 (1.26) | 0.84 (0.88) |
| log *β* (*κ*-*β*) | −0.79 (0.75) | 0.16 (0.87) |

**Figure 3.**
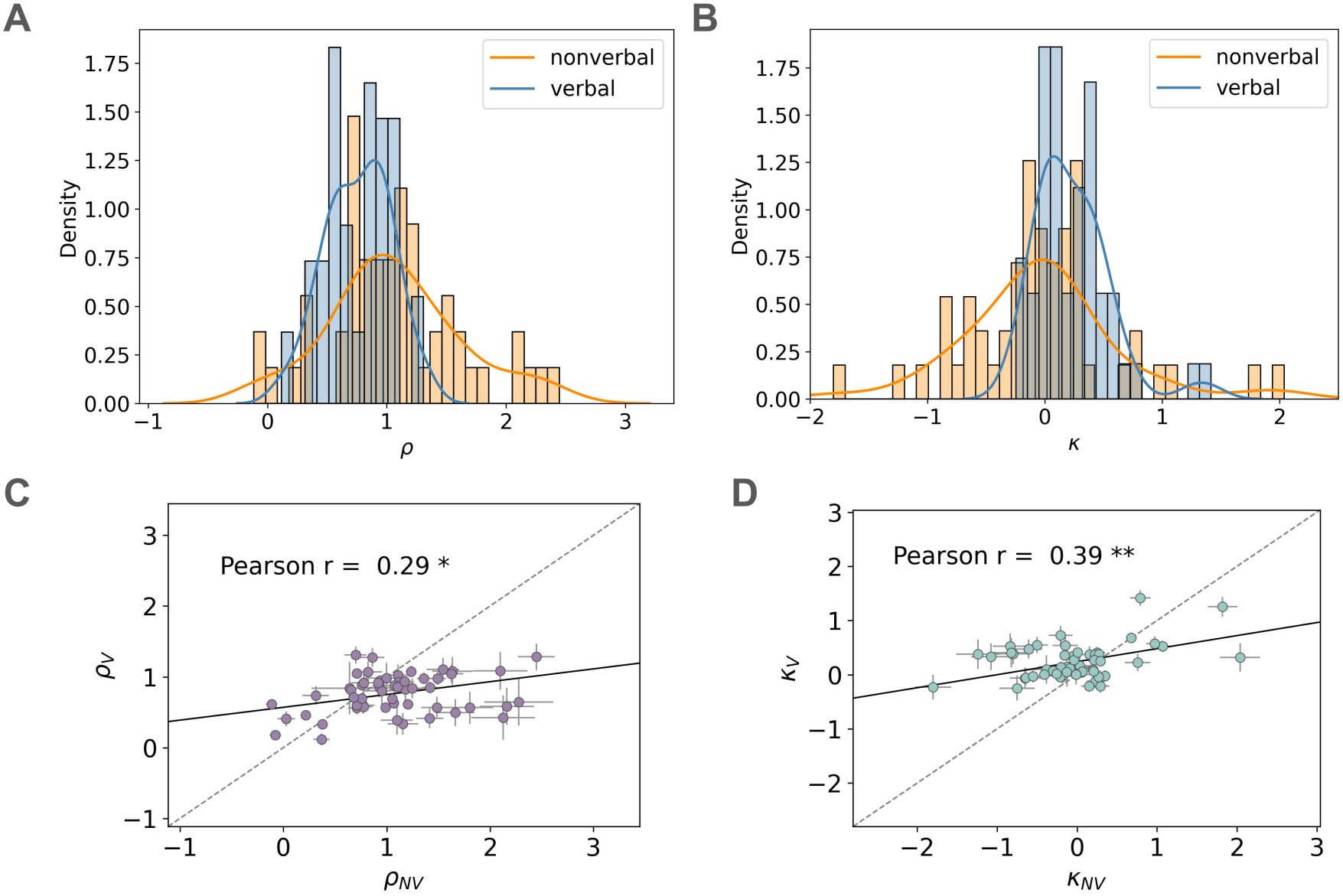
Bridging Verbal Nonverbal Gap. **A.** Distribution of fitted risk tolerance *ρ* in the nonverbal (orange) and verbal (blue) tasks, shown as histograms overlaid with kernel density estimates (*N* = 55 subjects). **B**. Same as A for *κ*. **C**. Nonverbal versus verbal *ρ* estimates. Black line is the Deming regression fit. Dashed line is *x* = *y*. Pearson *r* is reported on the plot (* for *p <* 0.05; ** for *p <* 0.01). **D**. Same as C for *κ*.

We found a moderate correlation between nonverbal and verbal task model fits per subject, significant at 0.01 level for kappa fits (Figures 3C and 3D; *ρ*: Pearson *r* = 0.29, *p* = 0.032; *κ*: Pearson *r* = 0.39, *p* = 0.003).

We expected decision response times to decrease with the absolute subjective value difference between the lottery and the surebet (absolute ΔSV, Materials and Methods): the smaller the difference the harder and, therefore, the slower is the choice (Alós-Ferrer et al., 2021; Krajbich et al., 2010). We ran fixed-effects regressions to test this relationship separately for the trial-wise subjective values obtained from each of the two considered functional forms of risk (model outputs detailed in tables S1 and S2, SI). In the *ρ*-*β* model, larger absolute value differences predicted faster responses (*b* = −0.079, 95% CI [ −0.124, − 0.034], *p <* 0.001) with no difference in slope between tasks (interaction *p* = 0.769). In the *κ*-*β* model, the effect was similar in the verbal task (*b* = − 0.084, 95% CI [ − 0.105, − 0.063], *p <* 0.001) but significantly weaker in the nonverbal task (interaction *b* = 0.061, 95% CI [0.034, 0.088], *p <* 0.001). In both models, responses were faster in the nonverbal than in the verbal task (*ρ*-*β*: *b*_*task*)_ = −0.432; *κ*-*β*: *b*_*task*_ = −0.462, all *p <* 0.001).

## Discussion

Risky choice has traditionally been studied using verbally described gambles in which reward magnitudes and probabilities are explicitly presented. Although this approach has yielded extensive evidence on human risk attitudes, it leaves open how people choose when risk is signaled by nonverbal sensory cues instead of symbolic numerical descriptions. Here, we developed a nonverbal paradigm and directly compared risk attitudes obtained from it with those derived from a conventional verbal task. Across two studies, participants built a risk map from sound in the nonverbal task. Those who showed sensitivity to both reward magnitude and probability, making it possible to recover stable subject-level risk parameters, were invited to participate in the verbal task. Overall, only about half of the participants showed sensitivity, suggesting that building a risk map from nonverbal cues is difficult for humans and many are lost in translation, as opposed to mapping delay discounting in our previous study (Lukinova et al., 2019). This may partly reflect the limited exposure, as neither the learning stages of the offline study nor the online study allowed extensive sampling of any particular probability. The remaining participants (*N* = 55) exhibited choice behavior that was broadly consistent with utility maximization, allowing us to estimate individual risk preferences using both expected-utility and mean-variance formulations and to compare those estimates across task formats.

Our main finding is that the nonverbal task produced a substantially broader distribution of inferred risk preferences than the verbal task. Whereas the verbal task reproduced the predominantly risk-averse patterns commonly reported in human decision-making studies (Holt et al., 2002; Tymula et al., 2013), the nonverbal task yielded estimates extending much further toward risk neutrality and risk seeking, together with substantially greater between-subject variability. Importantly, this pattern emerged under both model formulations, suggesting that it is not an artifact of a particular mathematical description of risk. Broader ranges of estimated risk attitudes have likewise been reported when risk is expressed through action, as in motor decision tasks (Wu et al., 2011).

One possible explanation is that decisions in the nonverbal task depended on additional perceptual and mnemonic processes that are largely absent from standard verbal paradigms. Although relatively few studies have examined risk preferences using explicitly nonverbal tasks (Wu et al., 2011; Balci et al., 2009; Hanks and Summerfield, 2017; de Gee et al., 2018), a substantial literature has documented systematic differences between decisions from description and decisions from experience (Hertwig and Erev, 2009). Increased risk seeking has been reported for experienced gambles relative to described gambles and can persist even after extensive training (Ludvig and Spetch, 2011; Heilbronner and Hayden, 2016). Likewise, repeated exposure to risky choices has been associated with shifts toward greater risk acceptance (Samuelson, 1963; Lopes, 1981; Klos et al., 2005). Our paradigm is not a pure experience-based task, participants were required to retrieve learned cue meanings and transform sensory signals into value representations on every trial. Consequently, behavior likely reflects an interaction between valuation processes and the cognitive demands associated with representing uncertain outcomes nonverbally.

The increased frequency of first-order stochastic dominance violations in the nonverbal task is consistent with this interpretation. In standard economic and psychological studies, violations of first-order stochastic dominance are often interpreted as evidence of misunderstanding, inattention, or heuristic strategies that are incompatible with expected utility maximization (Dertwinkel-Kalt and Köster, 2015). However, in a nonverbal setting, dominance violations may also reflect noise arising during the transformation of auditory cues into subjective representations of probability and reward magnitude. Indeed, model estimates indicated substantially greater choice noise in the nonverbal task.

Despite the differences between formats, risk estimates were positively correlated across the nonverbal and verbal tasks, so individuals who were relatively more risk seeking in one task tended to be so in the other. The correlation was moderate, not strong, indicating that risk attitudes reflect both a stable individual tendency and the way choice options are presented. This parallels the reliable individual differences in time preferences found across verbal and experiential formats (Lukinova et al., 2019), and suggests that economic preferences have trait-like components that generalize across representational formats while remaining sensitive to the cognitive processes used to evaluate options.

Response-time analyses revealed both commonalities and differences between task formats. Across tasks, decisions became faster as the absolute difference in subjective value increased, consistent with a large literature showing that choices are slower near indifference and faster when one option is clearly preferred (Moyer and Landauer, 1967; Ratcliff, 1978; Ratcliff and McKoon, 2008; Krajbich et al., 2010; Alós-Ferrer et al., 2021). This effect was observed under both risk models, suggesting that participants relied on subjective value comparisons in both verbal and nonverbal tasks. Responses were also faster overall in the nonverbal task. One possible interpretation is that decisions based on learned sensory cues rely more heavily on intuitive or cue-based processes than decisions based on explicit numerical descriptions (Rand et al., 2012). However, response time alone does not uniquely identify the underlying cognitive mechanism. Faster responses may alternatively reflect efficient value computation (Spiliopoulos and Ortmann, 2018), stronger cue-outcome associations (Logan, 1988), or differences in perceptual and motor demands across task formats (Ratcliff and McKoon, 2008). Because the evidence was also mixed across model specifications, we regard these findings as suggestive, not conclusive, of differences in the underlying decision process.

An important limitation is that our design cannot fully dissociate risk preference from perceptual uncertainty: imprecise perception of the auditory cues can itself produce choice patterns that resemble risk attitudes (Khaw et al., 2021; Frydman and Jin, 2022). We did not explicitly manipulate perceptual noise, making it difficult to separate variability arising from sensory representations from variability in valuation. Participants who formed less precise cue representations may have relied more heavily on simplifying heuristics, consistent with the view that heuristic behavior emerges from constraints on cognitive resources (Gardner et al., 2017). In addition, perceptual decisions are known to be influenced by previous choices and rewards, particularly when choice confidence is low (Braun et al., 2018; Lak et al., 2020). In exploratory analyses (SI), extending the choice model with history-based and heuristic components shifted the risk estimates only slightly but did not change the relationship between nonverbal and verbal estimates. Future studies that independently manipulate perceptual uncertainty and economic risk will be needed to disentangle these possibilities.

More broadly, our findings highlight the value of nonverbal paradigms for bridging economic decision-making research across species. Nonverbal tasks such as the present one provide a common behavioral framework that can be implemented across humans and animals while preserving key computational features of economic choice. The moderate correspondence between verbal and nonverbal risk estimates observed here suggests that such tasks capture meaningful individual differences while remaining connected to traditional human preference measures. Similar reliability across representational formats has previously been demonstrated for intertemporal choice, where preferences remain stable across verbal and nonverbal paradigms and translate well across different time horizons (Lukinova et al., 2019; Lukinova and Erlich, 2025; Xu et al., 2025).

In conclusion, nonverbal and verbal risk tasks are neither interchangeable nor unrelated. Nonverbal risk elicitation preserves meaningful individual differences that generalize across contexts while simultaneously revealing a broader range of behavioral phenotypes than is typically observed in verbally described gambles. These findings demonstrate that the representation of uncertainty itself contributes to measured risk attitudes and highlight the importance of integrating insights from economic decision making, perceptual choice and neuroscience studies when characterizing the mechanisms of risky behavior.

## Acknowledgments

EL acknowledges the support of the National Science Foundation of China (NSFC-31750110461), International Young Scholar Grant and Shanghai Eastern Scholar Program (Shanghai Municipal Education Commission) Talents Young Scholar Grant.

## Data Availability Statement

The task software, anonymized data, and analysis code needed to reproduce the main results and figures are available at a public GitHub repository (https://github.com/evgluk/risk_vnv).

## Supplementary Information Offline nonverbal risk task Learning stages

The learning stages comprised of learning to click on the reward port (Stage 1), to initiate the trial and to fixate on the initiation port (Stages 2 and 3), then to click on the blue circle (surebet port) to collect the constant reward with 100% probability (Stage 4), and finally to click on the yellow circle (lottery port) to familiarize with the variable reward and associated probability via sound cues (Stage 5). The ports defined in the Figure 1A correspond to the outlined stages. Subjects did not make any choices between surebet and lottery options during learning.

### Stage 1: Reward port

In the first stage, subjects were required to move the mouse cursor into the reward port and click it. To complete this stage, they had to collect reward in four trials, each with a reaction time below 5 seconds.

### Stage 2: Trial initiation

In this stage, the trial-initiation port was introduced. Subjects learned to click this port before moving to the reward port. The stage ended after four consecutive successful trials with reaction times below 5 seconds, or after a maximum of 60 trials. From Stage 2 onward, failing to use the initiation port triggered a first-order violation sound, turned all ports black and reset the screen.

### Stage 3: Fixation

This stage required subjects to keep the mouse cursor inside the initiation port while a pure tone was played. If the cursor left the port, the screen flashed black, a first-order violation sound played, and the fixation restarted. Once the tone ended, subjects could click the reward port. From Stage 4 onward, moving the cursor outside the fixation port before the sound ended produced the same violation response. The completion of this stage followed the same criteria as in Stage 2.

### Stage 4: Surebet port

This stage introduced the blue surebet port. Subjects initiated each trial by clicking on the initiation port and keeping the cursor inside until the pure sound ended. Then they clicked the blue surebet port, followed by the reward port. A reward sound was played and four coins were added to their purse, allowing the subjects to learn that the blue port represented the surebet: constant reward delivered always. The completion criteria remained unchanged. Subjects who did not achieve four consecutive rewards and received rewards in fewer than half of their trials failed the learning stage, terminating the experiment session.

### Stage 5: Reward magnitude and 50% probability

This stage introduced the yellow lottery port, which delivered one of the two extreme rewards (2 or 18 coins) depending on the pitch of the pure tone played at initiation (0.84 or 5.4 kHz, respectively). Constant click rate (8 clicks) representing 50% probability was added to the sound cue to differentiate the lottery option (yellow circle) from the surebet (blue circle). Subjects had to learn these tone–reward associations in the following two sequences: (i) maximum and minimum magnitudes were alternated for eight trials and (ii) four maximum magnitudes were followed by four minimum magnitudes, allowing each probability to be sampled sufficiently.

The presentation order of the blue and yellow ports and the outcomes of the random draws were predetermined and identical for all subjects. Completion required 16 rewarded, but not necessarily consecutive, trials. If a subject made a violation they returned to the same trial.

### Adaptive stages

During adaptive stages subjects started making choices between the surebet and the lottery options. There were several versions of the adaptive stages (e.g., adapting to only two rather than three probabilities). The text below and the corresponding Figure S1 describes the adaptive sequence and progression schedule used for the majority of the subjects in this study. Subjects were first assigned either to the magnitude-first (Schedule A) or to the probability-first learning order (Schedule B) of the adaptive stages (Figure S1).

#### Adaptive stage 1

used predetermined sequences involving two ports (blue for surebet and yellow for lottery option) and two lottery reward magnitudes (2 and 18 coins) with the lottery probability of 0.5 (as in the learning Stage 5). Subjects advanced by making no more than two first-order violations in the final 20 trials, with a maximum of 100 trials. First-order violations were mistakes where subjects selected a low reward lottery option (e.g., 50% chance of earning 2 coins) instead of a higher reward surebet option (e.g., 4 coins for sure). Those who did not meet this criterion saw their adaptive stage 1 total in coins and could not proceed to the adaptive stage 2. If subjects met the criterion, they completed four additional adaptive stages. Adaptive stages 2–5 each used 20-trial blocks and followed one of the two learning orders: magnitude-first vs. probability-first (Schedule A and B, respectively, in Figure S1). A stage was repeated until its completion criteria were met.

#### Adaptive stage 2

In the magnitude-first learning order (Schedule A), a third reward magnitude of 8 coins (2.52kHz) was added. To complete the stage, subjects had to make fewer than three first-order violations and choose the lottery at least as often for 18 coins as for 8 coins, i.e.

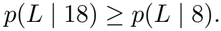

where *p*(*L* | *x*) denotes the probability of choosing the lottery given the lottery reward magnitude *x* while the lottery probability stayed constant, or vice versa for Schedule B.

**Figure S1.**
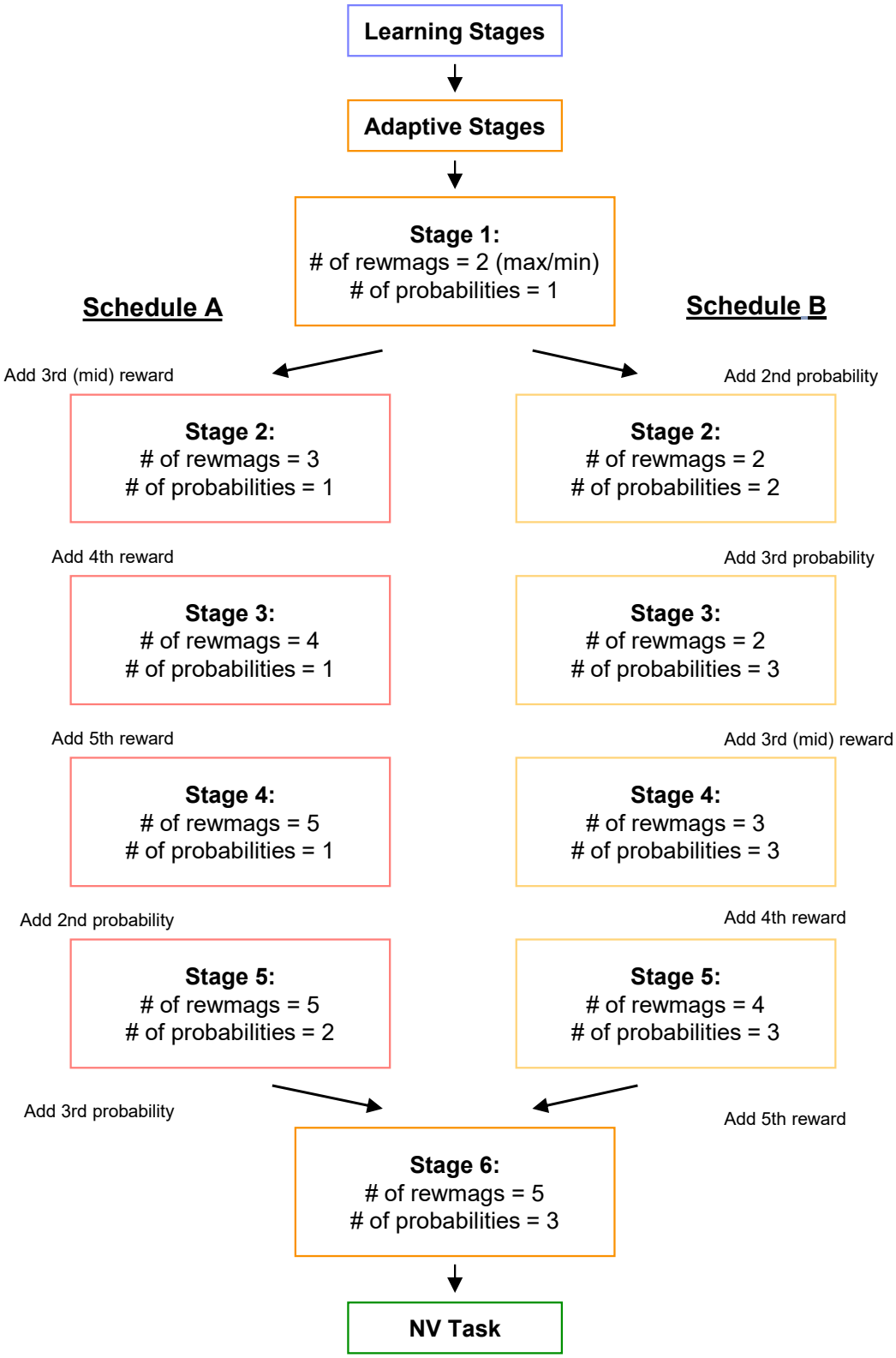
An example progression schedule from learning stages to adaptive stages with two schedules (magnitude-first and probability-first learning orders) and finally to the nonverbal risk task in the offline study.

In the probability-first learning order, either 0.75 (24 clicks) or 0.25 (2 clicks) was added as a second probability. A probability of 0.75 was added if subjects did not always choose the lottery for the 18-coin reward during the preceding 20 trials, whereas 0.25 was added if they always chose it. To complete the stage, subjects had to make no more than one first-order violation and be at least as likely to choose the lottery when the higher probability was presented while the lottery reward stayed the same:

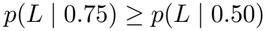

Or

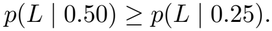

#### Adaptive stage 3

In the magnitude-first learning order, a fourth reward magnitude was added: 5 coins (1.56kHz) if *p*(*L* |8) ≥ 0.5, and 12 coins (3.48kHz) otherwise. Completion required fewer than three first-order violations and subjects to be at least as likely to choose the lottery as the reward magnitude increased. If the 5-coins reward was added:

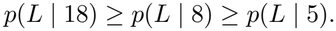

If the 12-coins reward was added:

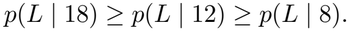

In the probability-first learning order, whichever probability was not introduced in stage 2, 0.25 or 0.75, was added. Completion required no more than two first-order violations and subjects to be at least as likely to choose the lottery as the reward probability increased:

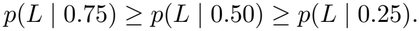

#### Adaptive stage 4

In the magnitude-first learning order, whichever reward magnitude was not introduced in stage 3 was added (5 or 12 coins). Completion required fewer than two first-order violations and the same ordered choice rates as in stage 3:

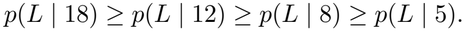

In the probability-first learning order, the 8-coins reward magnitude was added. Completion required no more than one first-order violation and subjects to be at least as likely to choose the lottery for 18 coins as for 8 coins:

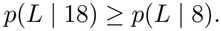

#### Adaptive stage 5

In the magnitude-first learning order, a second probability was added. A probability of 0.75 was added if *p*(*L* | 18) *<* 1 over the preceding 20 trials, whereas 0.25 was added if *p*(*L* | 18) = 1. Completion required no more than one first-order violation and subjects to be at least as likely to choose the lottery when the higher probability was presented while lottery reward stayed constant:

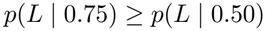

Or

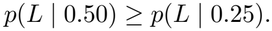

In the probability-first learning order, a fourth reward magnitude was added. The 5-coins reward was added if *p*(*L* | 8) ≥ 0.5 over the preceding 20 trials; otherwise, the 12-coins reward was added. Completion required no more than one first-order violation and the corresponding ordered choice rates. When 5 coins were added:

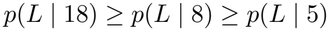

or when 12 coins were added:

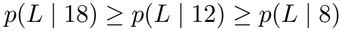

#### Adaptive stage 6

For both learning orders (schedules), stage 6 consisted of 30 trials and included all five reward magnitudes (0.84kHz – 2 coins, 1.56kHz – 5 coins, 2.52kHz – 8 coins, 3.48kHz – 12 coins, and 5.4kHz –18 coins) and all three probabilities with corresponding sound click rates (2 clicks – 25%, 8 clicks – 50%, 24 clicks – 75%), which were uniformly distributed and presented in random order. There was no completion criterion; all subjects continued towards the main nonverbal task.

### Nonverbal risk task

The probability distribution of the reward magnitudes depended on the performance of the subjects during their last adaptive stage. If subjects chose the lottery in at least half of the final 30 violation-free trials, the distribution was weighted towards 0.25 lottery probability, i.e. probabilities of 0.25, 0.50, and 0.75 occurred in 50%, 33.3%, and 16.7% of trials, respectively. Otherwise, the same probabilities occurred in 16.7%, 33.3%, and 50% of trials, respectively. A timeout occurred once the total number of violation-free trials across the nonverbal task exceeded 200 (per session).

## Online nonverbal risk task

There were slight variations in presenting the nonverbal risk task in the online study. In the second version (compared to the first version in Figure 2A), we added images of coins of what a subject would have earned, even if they lost the lottery on a given trial. We also added six forced trials in the beginning of the training phase. Here, by training we mean trials where coins did not count toward the total and by ‘forced trials’ that only one circle was on the screen to click on, either surebet or lottery option, to ensure subjects tried clicking each without worrying about losing the coins. For the first two versions there were 22 training and 180 real trials. In the third version the display of the reward was the same as in the first version, but we changed the choice set and the surebet became 6 (Materials and Methods), added six forced risk trials in the beginning of the training phase, and used 20 training and 216 real trials. The two follow-up sessions used the same design as the third version with 20 training and 168 real trials.

### Subjects’ fits

In both studies subjects were invited to follow-up sessions only if they showed sensitivity in choices during the nonverbal risk task. This was ensured by a generalized linear model (GLM) in Eq. 1. We not only assessed subjects’ sensitivity through checking the statistical significance of the slope coefficients. We also visualized their choices and added curves from the model fits. Examples of two subjects’ diagnostic plots from the online study are given in Figure S2. Although all choice data collected up to that point were used by the GLM to determine whether participants would be invited to the next session, the plots also provide the answer to sensitivity questions for the later half of the trials (second value in the square brackets).

In addition to the main models (*ρ*-*β* and *κ*-*β*), history-based components (perseveration, win-stay/lose-shift, and a lapse component) were combined with the utility model through mixing weights and fitted by maximum a posteriori (MAP instead of full MCMC) estimation with the same priors as the main models. In win-stay/lose-shift, a win is a chosen lottery with a positive reward, a loss is a chosen lottery with zero reward, and a chosen surebet counts as a neutral win, so perseveration and win-stay/lose-shift have no free parameters of their own. MAP estimates agreed closely with the posterior means of the main models (all *r >* 0.99), and while adding the history components shifted slightly (+0.003 to +0.05) the risk preference estimates, the nonverbal-verbal difference was unchanged as well as the correlation between nonverbal and verbal estimates.

### Modeling RTs

The fits from the *ρ*-*β* (rhobeta) and *κ*-*β* (kappabeta) models were then used to create individual trial subjective values (SVs) and difference in SVs between the lottery and the surebet (Δ*SV*). Another such variable that changed its value every trial was participants’ response time (RT). Both the RTs and the absolute Δ*SV* are shown to be skewed in Figure S3 (for SVs created from the kappabeta fits). Still, Pearson correlation is significant for these two variables for most of the probabilities within the Verbal task, and in the expected direction: the bigger is the absolute difference between subjective values of the lottery and the surebet the smaller is the decision response time.

**Figure S2.**
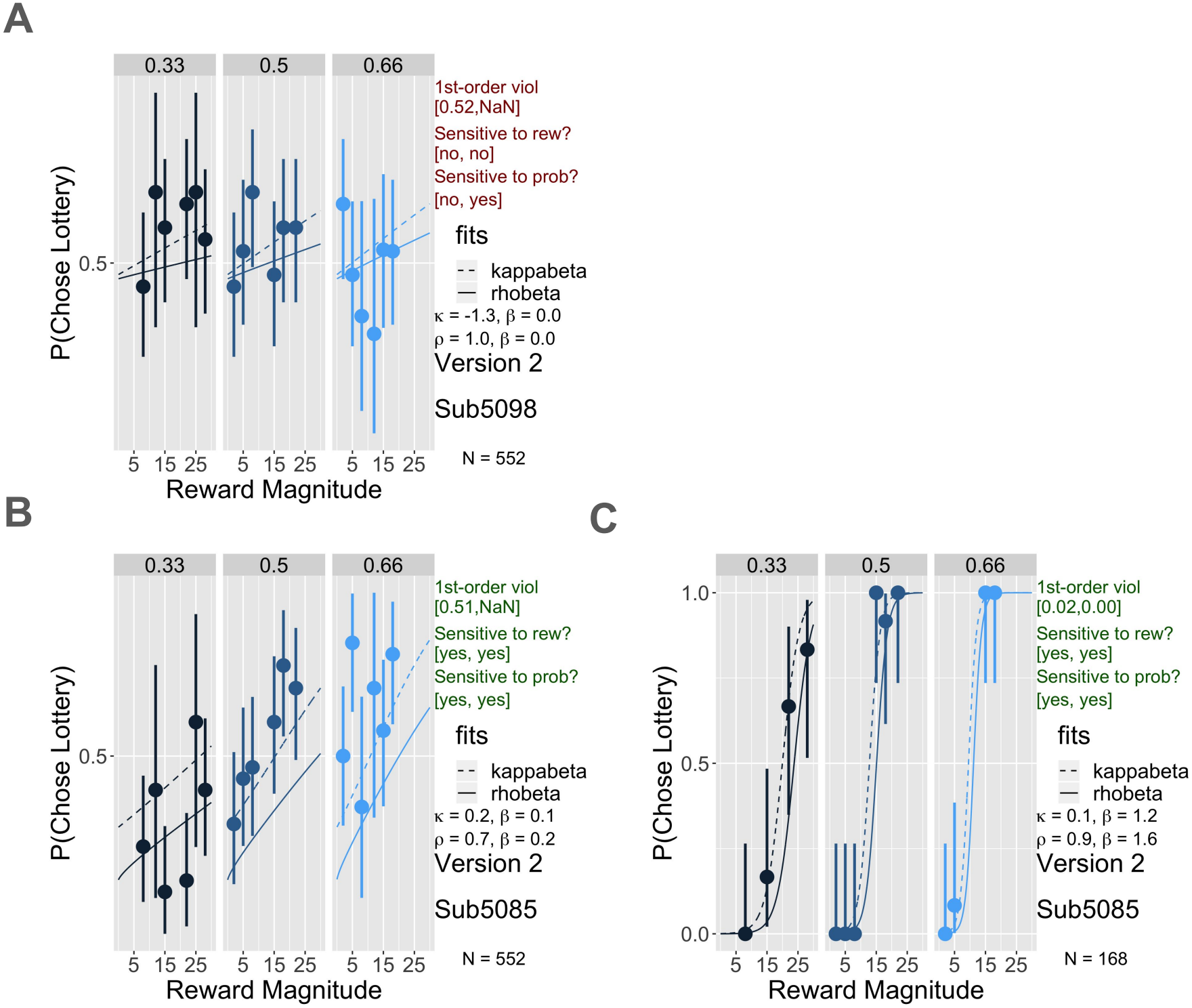
Example subjects’ fits. The top subplot (A) shows a subject who did not fulfill the criteria in the nonverbal risk task and was not invited to the follow-up sessions. The bottom subplot (B) shows a subject who fulfilled the criteria in the nonverbal risk task, i.e. was sensitive to both lottery reward and lottery probability, and participated in the verbal risk task (C). The three facets within each plot show distinct lottery probability, lottery magnitude is the x-axis and probability of choosing the lottery - y-axis. The circles with error bars are the mean and the standard deviation of binned choices. The fits from the *ρ*-*β* (rhobeta) and *κ*-*β* (kappabeta) model are shown as curves and as parameter values next to the diagnostic plot. Sensitivity to reward and probability and the share of first-order violations were assessed overall and for the later half of the trials with two values in square brackets, respectively.

**Figure S3.**
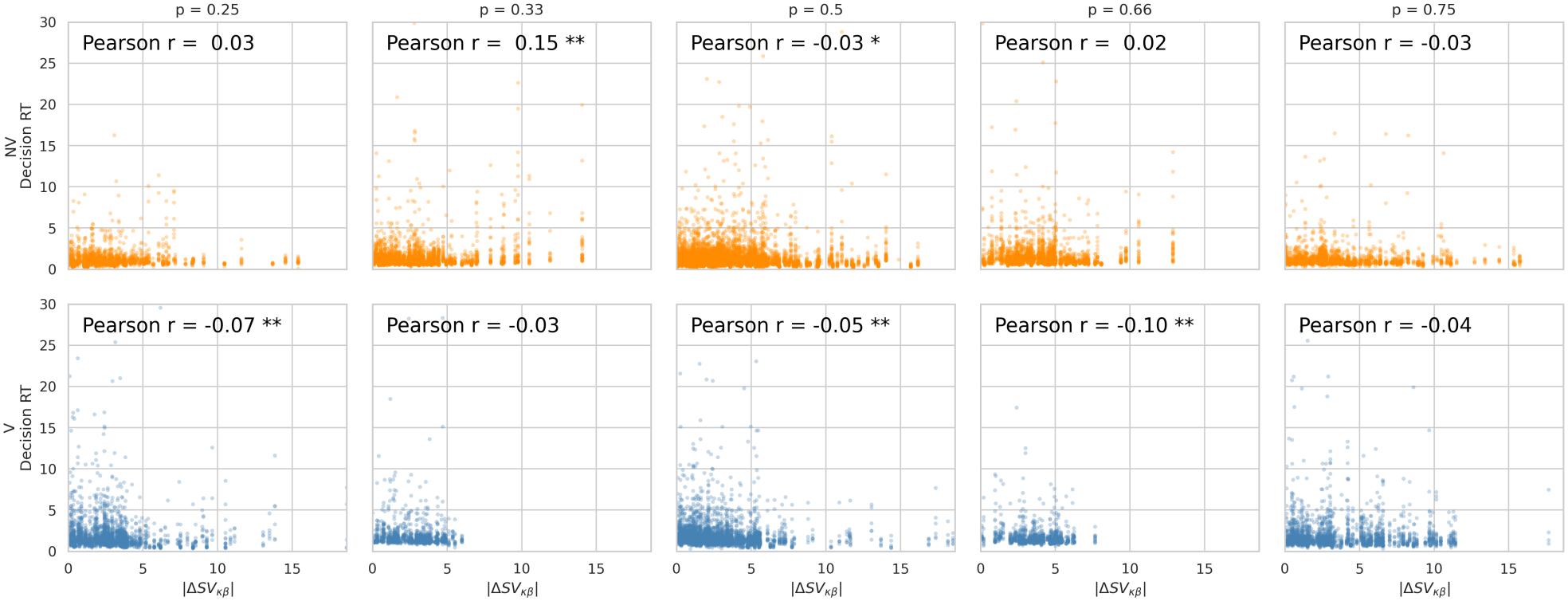
Absolute value difference |Δ*SV*_*κβ*_| versus decision RT, shown separately for the nonverbal (top row) and verbal (bottom row) tasks and for each lottery probability (columns). Each point is one trial. Pearson correlations are computed per panel on all trials (* *p <* .05, ** *p <* .01). The y-axis is truncated at 30 s for display only, correlations use all data.

Correlation analysis treats trials as independent. Instead, to formally test the relationship between |Δ*SV*| and decision RT and account for the repeated trials within each subject, we ran fixed-effects regressions with clustered standard errors by subject. Tables S1 and S2 show the results of the regressions for rhobeta and kappabeta, respectively.

**Table S1.**
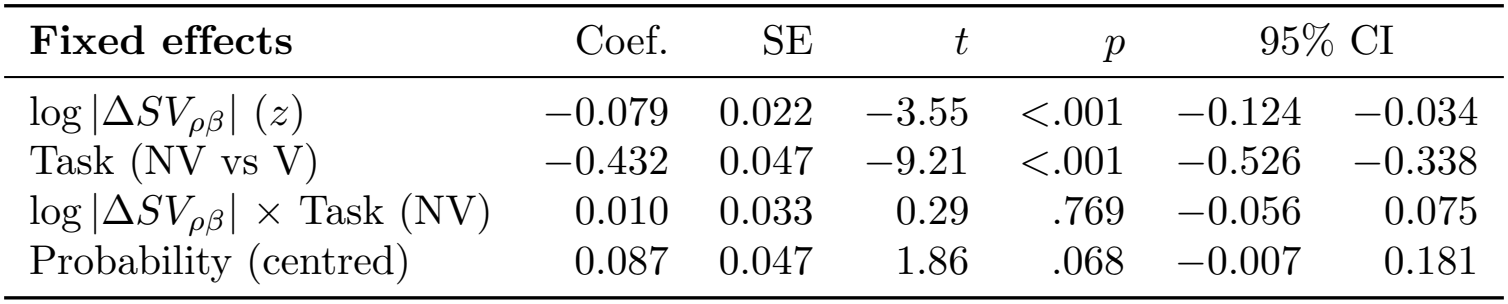
Fixed-effects regression of log decision RT on |Δ*SV*_*ρβ*_| (*N* = 28,302 trials, 55 subjects).

| **Fixed effects** | Coef. | SE | *t* | *p* | 95% CI |  |
|---|---|---|---|---|---|---|
| log \|Δ*SV*<sub>*ρβ*</sub>\| (*z*) | −0.079 | 0.022 | −3.55 | <.001 | −0.124 | −0.034 |
| Task (NV vs V) | −0.432 | 0.047 | −9.21 | <.001 | −0.526 | −0.338 |
| log \|Δ*SV*<sub>*ρβ*</sub>\| × Task (NV) | 0.010 | 0.033 | 0.29 | .769 | −0.056 | 0.075 |
| Probability (centred) | 0.087 | 0.047 | 1.86 | .068 | −0.007 | 0.181 |

**Table S2.** Fixed-effects regression of log decision RT on |Δ*SV*_*κβ*_| (*N* = 28,302 trials, 55 subjects).

| **Fixed effects** | Coef. | SE | *t* | *p* | 95% CI |  |
|---|---|---|---|---|---|---|
| log \|Δ*SV*<sub>*κβ*</sub>\| (*z*) | −0.084 | 0.010 | −8.14 | <.001 | −0.105 | −0.063 |
| Task (NV vs V) | −0.462 | 0.048 | −9.56 | <.001 | −0.558 | −0.365 |
| log \|Δ*SV*<sub>*κβ*</sub>\| × Task (NV) | 0.061 | 0.014 | 4.48 | <.001 | 0.034 | 0.088 |
| Probability (centred) | 0.101 | 0.045 | 2.24 | .029 | 0.010 | 0.191 |

